# Surface-Aligned Fitting (SAF): A Geometric Method for Assessing Surface-Level Fit of *β*-Sheets to Medium-Resolution Cryo-EM Density Maps

**DOI:** 10.64898/2026.12.01.770647

**Authors:** Farhan Dehan, Salim Sazzed

**Affiliations:** Department of Computer Science, Georgia Southern University, Statesboro, Georgia, USA

**Keywords:** cryo-electron microscopy, *β*-sheets, structural validation, density maps, geometric fitting, Surface-Aligned Fitting

## Abstract

In medium-resolution cryo-EM density maps (4.5–8.0 Å), protein secondary-structure elements, including *α*-helices and *β*-sheets, are detectable, although the density distribution and geometric characteristics vary among individual elements. At these resolutions, *β*-sheets are expected to appear as thin, surface-like regions of density, although variations in density distribution and quality may result in deviations from this expected shape. Existing map–model validation metrics, which assess overall agreement between atomic models and density maps, are not specifically designed to evaluate how well the observed density conforms to the expected geometry of individual *β*-sheets. We present Surface-Aligned Fitting (SAF), a geometry-based method that quantifies this conformity for individual *β*-sheets. SAF uses the centerlines of the constituent *β*-strands to construct an expected *β*-sheet region and a surrounding region. SAF then scores how well the density in the expected *β*-sheet region forms the thin, surface-like layer anticipated at medium resolution, together with the extent to which this density is distinguishable from the lower density in the surrounding background region. These are combined in a modified F1-based objective, the J-score, which balances the presence of a surface-like density layer in the expected region against its contrast with the surrounding background. The SAF score for a *β*-sheet is the maximum J-score across the range of density thresholds evaluated. We applied SAF to 3,627 *β*-sheets from 862 PDB-chain combinations represented by 474 PDB–EMDB pairs. SAF scores ranged from 0.4283 to 0.9465 (median 0.7461, mean 0.7297). Median scores were 0.7595 for 4.5–5.5 Å (2,012 *β*-sheets), 0.7408 for 5.5–6.5 Å (748), and 0.7115 for 6.5–8.0 Å (867). SAF thus provides an element-level measure of how well the density supports the expected geometry of individual *β*-sheets, complementing existing global and local map–model validation measures and potentially supporting better model fitting in medium-resolution cryo-EM maps.

## 1 Introduction

Cryo-electron microscopy (cryo-EM) enables the determination of three-dimensional structures of biological macromolecules and large protein complexes Fernandez-Leiro and Scheres [2016], Sazzed [2024], Carroni and Saibil [2016], Nogales and Mahamid [2024]. Advances in image acquisition, sample preparation, and computational reconstruction have substantially improved the resolution of cryo-EM density maps. However, many structures remain available at intermediate resolutions (approximately 4.5–8.0 Å), where the overall organization of proteins and their secondary structural elements can often be identified, but detailed atomic features are not consistently resolved Cheng et al. [2015]. At these resolutions, interpreting the density and evaluating the accuracy of fitted atomic models remain challenging, particularly because density quality can vary considerably across different regions of the same structure Jiang et al. [2001], Lawson et al. [2021].

Among the features that can often be identified at these resolutions, protein secondary structures—particularly *α*-helices and *β*-sheets—provide important structural cues for interpreting medium-resolution cryo-EM maps, even when individual atomic details are not clearly resolved. Their characteristic geometric arrangements help identify structural features and assess how well these features correspond to the observed density. A *β*-sheet typically consists of multiple neighboring *β*-strands that collectively form an extended, sheet-like structure Si and He [2014]. Although individual *β*-strands are typically not resolved at medium resolution, the *β*-sheet they form can appear as a thin, surface-like region of density.

However, the presence of a modeled *β*-sheet within a density map does not necessarily indicate that its geometry is adequately supported by the observed density. The extent to which the density conforms to the expected *β*-sheet geometry, and how clearly it is distinguishable from the surrounding background, may vary considerably across individual *β*-sheets. Because the density between neighboring strands is not resolved and because contrast with the surrounding background varies regionally, assessing this conformity is difficult. These challenges highlight the need for quantitative approaches that evaluate the conformity of the density to *β*-sheet geometry for individual *β*-sheets, rather than relying exclusively on overall map–model agreement.

Several approaches have been developed to assess the agreement between cryo-EM density maps and their associated atomic models. Common map–model validation measures, including real-space correlation coefficients and other fit-to-map metrics, quantify the overall agreement between experimental density and density calculated from atomic models. More localized measures have also been introduced to evaluate the support for individual structural features. For example, Q-scores quantify the resolvability of individual atoms by comparing their local density profiles with idealized reference profiles Pintilie et al. [2020]. However, at intermediate resolutions, where individual atomic features may not be clearly resolved, Q-scores provide limited information about the support for larger structural features. Another approach uses Z-scores to assess the resolvability of individual secondary-structure elements (SSEs), including *α*-helices and *β*-strands, by comparing cross-correlation scores at their modeled positions with those obtained after small positional displacements Pintilie and Chiu [2018]. Although these approaches provide useful information about atomic resolvability and local structural support, they do not explicitly characterize how well the density conforms to the overall geometry of an individual *β*-sheet, including its constituent strands and inter-strand regions.

A local shape-based approach has also been introduced to assess how well the density surrounding an *α*-helix conforms to a cylindrical shape in medium-resolution cryo-EM maps Sazzed et al. [2020]. However, the geometry of *β*-sheets differs substantially from that of *α*-helices. Whereas helices exhibit an approximately cylindrical arrangement, *β*-sheets form extended, surface-like arrangements of multiple strands oriented side by side, with inter-strand gaps and variations in their overall geometry. Consequently, an approach designed around the cylindrical geometry of helices cannot directly characterize the conformity of the density across an entire *β*-sheet.

In this study, we introduce Surface-Aligned Fitting (SAF), a quantitative method for assessing how well the density conforms to the expected geometry of individual *β*-sheets in medium-resolution cryo-EM maps. SAF uses the centerlines of constituent *β*-strands to construct an expected *β*-sheet region, expanding the strand-centered regions to span the inter-strand gaps that are not resolved at these resolutions. An additional surrounding region provides a local reference for distinguishing *β*-sheet-associated density from the lower density in its surroundings. SAF evaluates this conformity across a range of density thresholds and selects the threshold that maximizes a modified F1-based objective, the J-score, which balances the presence of a surface-like density layer in the expected region against its contrast with the surrounding background. The maximum J-score is reported as the SAF score, providing an element-level measure of how well the density conforms to *β*-sheet geometry that complements existing map–model and structural validation measures.

## 2 Methods

The initial dataset comprised 4,791 deposited *β*-sheets from 972 nonredundant protein chains across 495 cryo-EM structures Pial et al. [2026]. Of these, 459 *β*-sheets were interchain-associated (i.e., part of multiple chains) and were excluded, leaving 4,332 intrachain *β*-sheets. Each *β*-sheet was assigned to one of three resolution bins according to the resolution of its associated cryo-EM map: Bin 1 (4.5 ≤ resolution < 5.5 Å), Bin 2 (5.5 ≤ resolution < 6.5 Å), and Bin 3 (6.5 ≤ resolution ≤ 8.0 Å). Map resolution is the global resolution reported in the EMDB entry.

To assess how well the density conforms to the expected geometry of an individual *β*-sheet at the surface level in medium-resolution cryo-EM maps, we developed Surface-Aligned Fitting (SAF). SAF identifies the density threshold that best supports a surface-like density layer by considering two complementary characteristics: (1) the presence of density within the expected *β*-sheet region (coverage) and (2) the extent to which *β*-sheet-associated density is distinguishable from the lower density in the surrounding background region. SAF uses a centerline-based voxel representation of the constituent *β*-strands to define the expected and surrounding regions, and a threshold-optimization procedure to determine the final SAF score, as described below.

### 2.1 Representation of *β*-Sheets and Construction of Evaluation Regions

Each *β*-strand belonging to a *β*-sheet is represented by its centerline, derived from the C*α* coordinates *P*_1_, …, *P*_*n*_ of its residues in the atomic model obtained from the Protein Data Bank (PDB). Centerline points are computed as the binomial-weighted average *Q*_*i*_ = (*P*_*i*−1_ + 2*P*_*i*_ + *P*_*i*+1_)/4 for 2 ≤ *i* ≤ *n* − 1, with one-sided extrapolation at the two endpoints. The points are parameterized by cumulative chord length, and a natural cubic spline is fitted to each coordinate. The spline is densely sampled (approximately 0.05 Å spacing), and this dense centerline is used to compute the minimum distance from each voxel to the strand. Rather than explicitly reconstructing a continuous *β*-sheet surface, SAF uses these centerlines to construct a voxel-based representation of the expected *β*-sheet region.

Because SAF evaluates density using raw map values, the original density intensity values were retained without normalization, clipping, or rescaling; the threshold search range is then determined individually for each *β*-sheet (see below). The EMDB density maps were not resampled; the original voxel size, density values, and coordinate origin were preserved.

A radius of 2.5 Å is applied around the centerline of each *β*-strand as a heuristic geometric approximation of its spatial extent. Given the typical separation of approximately 4.5–5.0 Å between adjacent *β*-strand backbones, the expanded regions of neighboring strands meet or overlap, so that the inter-strand gaps are spanned. The union of these expanded regions, with overlapping voxels counted only once, defines the expected *β*-sheet region *B*, a continuous, surface-like representation of the overall *β*-sheet geometry. *B* approximates the spatial extent within which *β*-sheet density is expected and thus defines the region over which conformity to the expected geometry is evaluated.

To evaluate the density immediately surrounding the *β*-sheet, an additional region is defined using a 4.0 Å radius around the strand centerlines. The surrounding region, denoted *O*, consists of voxels located outside the 2.5 Å radius but within the 4.0 Å radius around the strand centerlines; *O* therefore excludes the inner 2.5 Å region and represents the density immediately surrounding *B*.

The construction of *B* and *O* is illustrated in Figure 1 for an example *β*-sheet (PDB 9N5K, chain A, sheet AB1): the modeled *β*-sheet is shown within its experimental cryo-EM density map, together with the generated centerlines for its constituent *β*-strands, the voxel-based inner region *B* (voxels within 2.5 Å of the centerlines, shown in magenta), and the surrounding shell *O* (voxels beyond 2.5 Å and within 4.0 Å of the same centerlines, shown in light yellow).

**Figure 1:**
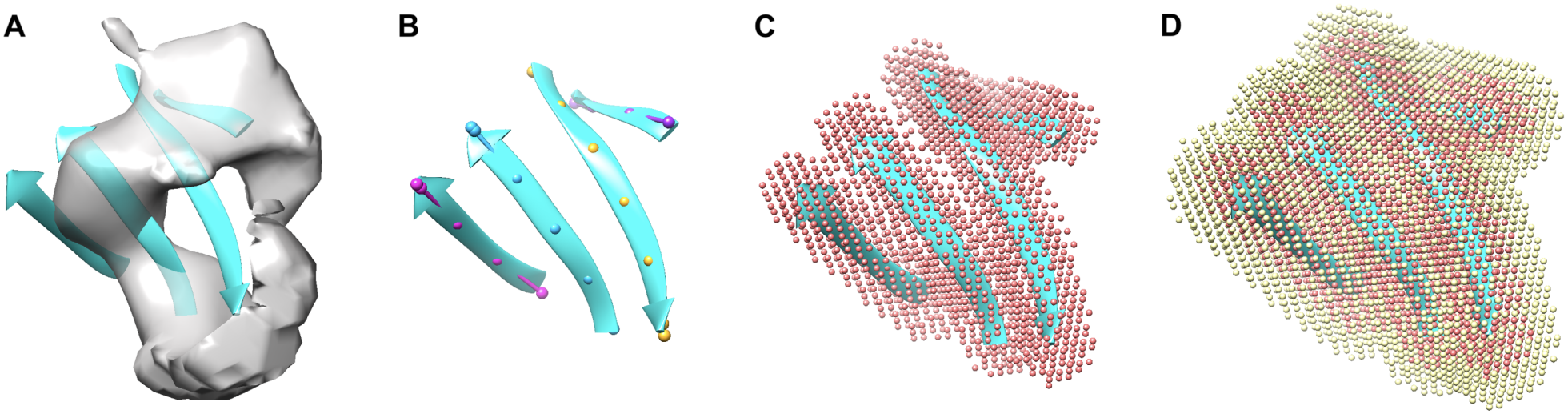
Visualization of a *β*-sheet and its voxel-based evaluation regions in Surface-Aligned Fitting (SAF). (A) Backbone representation of a *β*-sheet composed of multiple *β*-strands, shown within its corresponding experimental cryo-EM density map. (B) Generated centerlines for the individual *β*-strands of the same *β*-sheet. (C) Voxel-based representation of the inner region (*B*, magenta), comprising voxels within 2.5 Å of the strand centerlines. (D) Surrounding shell (*O*, light yellow), comprising voxels located beyond 2.5 Å and within 4.0 Å of the same centerlines. The inner region is also shown in magenta for reference. The example corresponds to PDB 9N5K, chain A, sheet AB1, with a native voxel spacing of 0.92 Å.

### 2.2 Voxel Classification and Precision–Recall Calculation

For a given density threshold, voxels are classified according to their spatial location and original, unnormalized density value. True positives (TP) are above-threshold voxels within the expected *β*-sheet region (*B*), and false negatives (FN) are below-threshold voxels within *B*. False positives (FP) are above-threshold voxels within the surrounding region (*O*), excluding voxels within 2.5 Å of any atom in the PDB model other than those belonging to the target *β*-sheet. This proximity radius matches the 2.5 Å radius used to approximate the spatial extent of each strand, so that density attributable to neighboring atoms is not counted against the target sheet. Hydrogens were included in the proximity test when present.

Precision (*P*) and recall (*R*) are calculated as

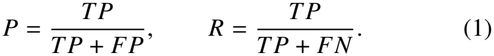

Recall measures the proportion of voxels in the expected *β*-sheet region that are supported by above-threshold density. Precision measures, among the above-threshold voxels retained after the atomic-coordinate exclusion, the proportion that belong to the expected *β*-sheet region. Precision therefore provides a local measure of how well the density associated with the *β*-sheet is distinguished from density in its surrounding background region.

For each *β*-sheet, density values were extracted from all voxels within a 4.0 Å radius of its constituent strand centerlines, that is, from *B* ∪ *O*, using the original, unnormalized values. The minimum (MIN) and maximum (MAX) density values among these voxels defined the threshold search range. When MAX > MIN, this range was divided into 50 equal intervals, yielding 51 threshold values including both endpoints. The J-score, which combines *P* and *R* at each threshold, is defined below.

### 2.3 J-Score Optimization and SAF Score Calculation

To identify the density threshold that best supports a surface-like density layer, we employ a modified F1-based objective, referred to as the J-score. First, the F1-score is calculated from precision and recall:

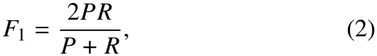

with *F*_1_ defined as zero when *P* + *R* = 0. The J-score is then defined as

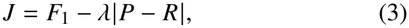

where *P* and *R* represent precision and recall, respectively, and *λ* weights the penalty applied to differences between them; with *λ* = 0.40, *J* ranges from −0.40 to 1. Five candidate values of *λ* (0.10, 0.25, 0.35, 0.40, and 0.50) were evaluated. The weighting parameter was selected through visual assessment of 20 *β*-sheet cases by comparing the agreement between the modeled *β*-sheet geometry and the corresponding cryo-EM density with the resulting SAF scores. A value of *λ* = 0.40 was selected for all subsequent analyses.

The J-score is calculated independently at each evaluated density threshold. For each *β*-sheet, the threshold yielding the highest J-score is selected as the optimal threshold, and the corresponding maximum J-score is reported as the SAF score:

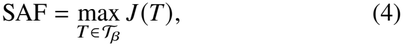

where *T*_*β*_ denotes the set of 51 density thresholds determined individually for each eligible *β*-sheet.

The threshold optimization accounts for the trade-off between density within the expected *β*-sheet region and distinguishability from the surrounding background. At a low threshold, a large proportion of the expected *β*-sheet region may be supported by above-threshold density, resulting in high recall. However, this may also include substantial density from the surrounding shell, increasing FP and reducing precision. Conversely, a high threshold may reduce the inclusion of surrounding density but also exclude density within the expected *β*-sheet region, thereby reducing recall. The maximum J-score identifies the threshold that provides the best balance between these two criteria.

## 3 Results

### 3.1 Overall SAF Scores and Visual Assessment

Of the 4,332 intrachain *β*-sheets, 3,673 were successfully processed; 648 had no usable strand, and 11 had chain-preparation errors. Among the successfully processed entries, 46 had a zero-valued density range due to map-model misalignment; these were excluded from the quantitative analysis. The final quantitative dataset therefore comprised 3,627 *β*-sheets: 2,012 in Bin 1, 748 in Bin 2, and 867 in Bin 3. Table 1 summarizes the distribution of *β*-sheets by resolution bin and number of constituent strands; single-strand entries were retained.

**Table 1.** Distribution of *β*-sheets included in quantitative analyses by the number of constituent strands across the three resolution bins.

| **Strands** | **Bin 1** | **Bin 2** | **Bin 3** | **Total** |
|---|---|---|---|---|
| 1 | 39 | 20 | 73 | 132 |
| 2 | 743 | 222 | 294 | 1,259 |
| 3 | 422 | 167 | 177 | 766 |
| 4 | 440 | 192 | 188 | 820 |
| 5 | 195 | 91 | 61 | 347 |
| ≥ 6 | 173 | 56 | 74 | 303 |
| Total | 2,012 | 748 | 867 | 3,627 |

Table 2 summarizes the overall distributions of SAF and the associated precision, recall, and F1-score values at the threshold maximizing the J-score for each *β*-sheet. The median SAF score was 0.7461, with a mean of 0.7297 and a standard deviation of 0.0805. SAF scores ranged from 0.4283 to 0.9465, with an interquartile range (IQR) of 0.1037. The median precision, recall, and F1-score were 0.7467, 0.7708, and 0.7561, respectively.

**Table 2.** Overall distribution of SAF scores and associated evaluation metrics across 3,627 *β*-sheets with 51 evaluated thresholds. Precision, recall, and F1-score were calculated at the threshold maximizing the J-score for each individual *β*-sheet.

| Metric | Median | Mean | SD | IQR | Range |
|---|---|---|---|---|---|
| SAF score | 0.746 | 0.730 | 0.081 | 0.104 | 0.428–0.947 |
| Precision | 0.747 | 0.730 | 0.082 | 0.107 | 0.441–0.952 |
| Recall | 0.771 | 0.764 | 0.070 | 0.087 | 0.480–1.000 |
| F1-score | 0.756 | 0.745 | 0.071 | 0.097 | 0.480–0.950 |

Figure 2 shows the distribution of SAF scores across the 3,627 analyzed *β*-sheets. The largest concentration of scores occurred between 0.75 and 0.80 (1,073 cases, 29.6%). Overall, 2,921 cases (80.5%) had SAF scores between 0.65 and 0.85, while 31 cases (0.9%) had scores below 0.50. Seven cases (0.2%) had scores above 0.90.

**Figure 2:**
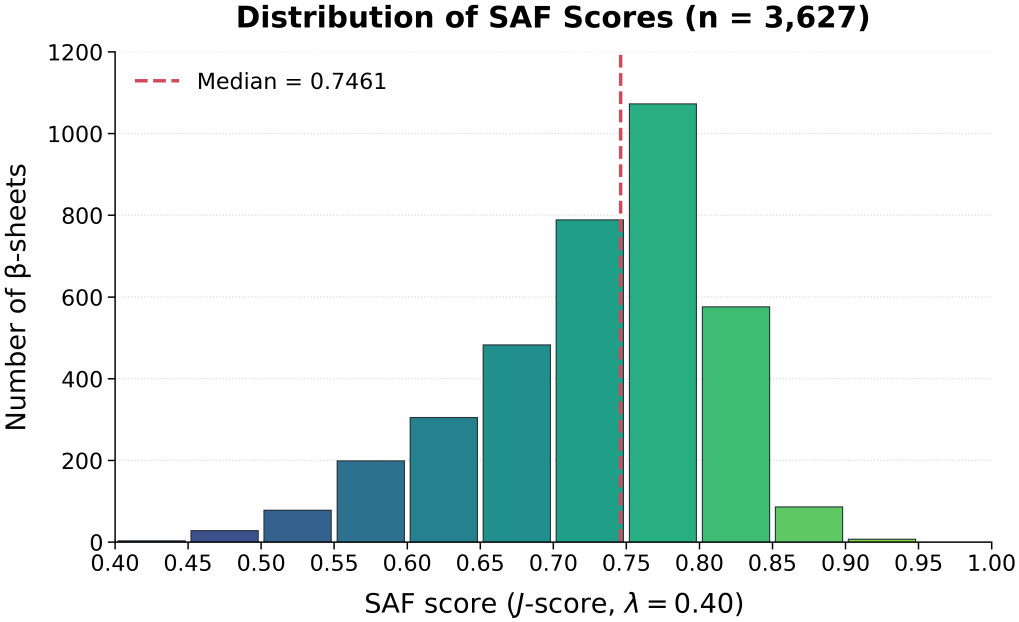
Distribution of SAF scores across 3,627 individual *β*-sheets using *λ* = 0.40.

To assess whether SAF scores reflect the observed quality of fit, we visually inspected representative *β*-sheets spanning a range of scores. Figure 3 shows examples spanning lower (SAF = 0.570 and 0.617) to higher (SAF = 0.795) scores within this dataset, together with their cryo-EM density and fitted models.

**Figure 3:**
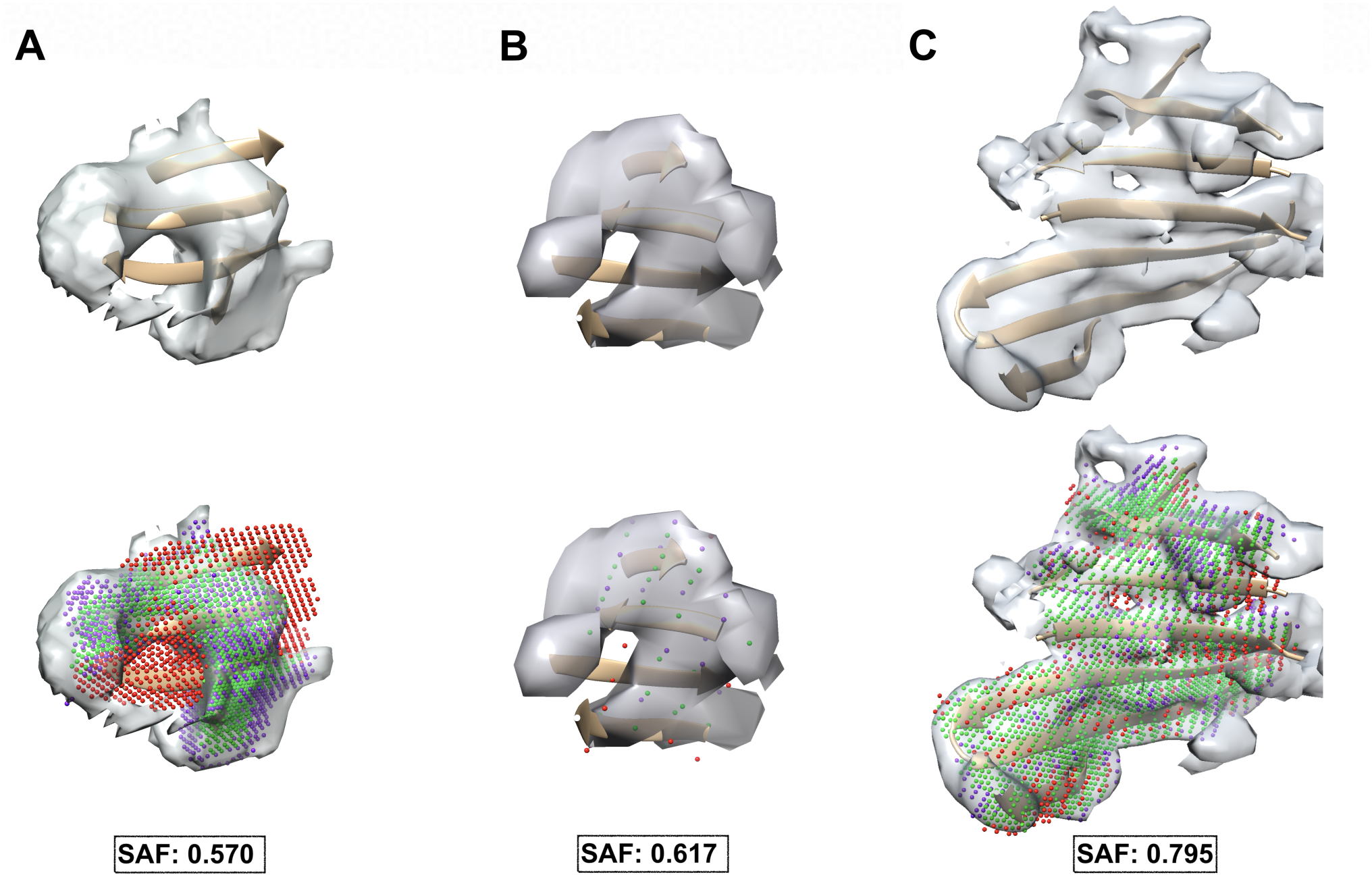
Comparison of *β*-sheets with different Surface-Aligned Fitting (SAF) scores. The examples illustrate differences in the agreement between the expected spatial extent of each *β*-sheet and the observed cryo-EM density. The top row shows the atomic model of each *β*-sheet (tan ribbons) within the corresponding cryo-EM density (gray surface). The bottom row shows the voxel-wise classification at the density threshold that maximizes the J-score for each *β*-sheet: true positives (TP) are shown in green, false negatives (FN) in red, and false positives (FP) in purple. (A) PDB 9N5K, chain A, sheet AB1 (SAF score: 0.570). (B) PDB 9CBC, chain P, sheet AJ9 (SAF score: 0.617). (C) PDB 7F46, chain C, sheet AA1 (SAF score: 0.795). The voxel grids retain the original voxel spacing of each cryo-EM map; therefore, the spacing between adjacent voxels differs across the examples. All SAF scores were computed using *λ* = 0.40.

### 3.2 SAF Scores Across Resolution Bins

The 3,627 analyzed *β*-sheets represent three resolution ranges: Bin 1 (4.5–5.5 Å), Bin 2 (5.5–6.5 Å), and Bin 3 (6.5–8.0 Å), with 2,012, 748, and 867 *β*-sheets, respectively. Table 3 summarizes the SAF distributions and the corresponding precision, recall, and F1-score values in each bin.

**Table 3.**
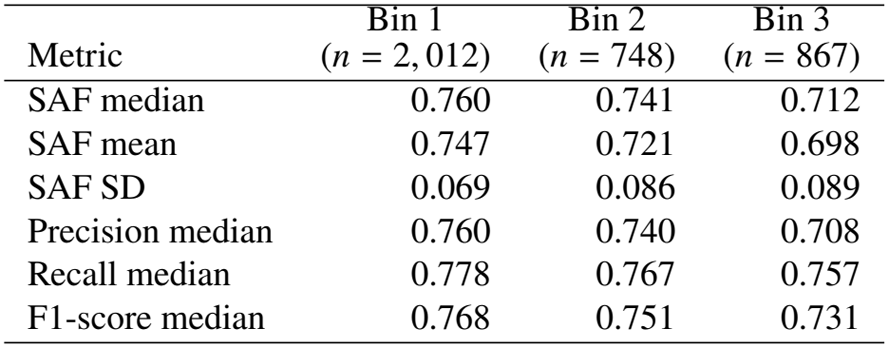
SAF and associated metric distributions across the three resolution bins. All cases included in this table had 51 evaluated thresholds.

| Metric | Bin 1<br>(*n* = 2, 012) | Bin 2<br>(*n* = 748) | Bin 3<br>(*n* = 867) |
|---|---|---|---|
| SAF median | 0.760 | 0.741 | 0.712 |
| SAF mean | 0.747 | 0.721 | 0.698 |
| SAF SD | 0.069 | 0.086 | 0.089 |
| Precision median | 0.760 | 0.740 | 0.708 |
| Recall median | 0.778 | 0.767 | 0.757 |
| F1-score median | 0.768 | 0.751 | 0.731 |

The median SAF scores were 0.7595, 0.7408, and 0.7115 for Bins 1, 2, and 3, respectively. The corresponding means were 0.7465, 0.7211, and 0.6981, with standard deviations of 0.0692, 0.0864, and 0.0887. Thus, the quantitative results show progressively lower SAF values across the three bins, which represent progressively lower-resolution ranges. Median precision was 0.7601, 0.7396, and 0.7083, while median recall was 0.7782, 0.7669, and 0.7568 for Bins 1, 2, and 3, respectively. Median F1-scores were 0.7677, 0.7510, and 0.7313.

## 4 Discussion

### 4.1 SAF Scores and Assessment of *β*-Sheet Density Agreement

Most of the 3,627 analyzed *β*-sheets had SAF scores above 0.55, with many exceeding 0.70, indicating moderate to good density agreement. SAF scores were concentrated around the median of 0.7461, with 80.5% of values between 0.65 and 0.85 and a standard deviation of 0.0805. Both tails were small: only 31 *β*-sheets (0.9%) scored below 0.50, and only 7 (0.2%) scored above 0.90. Thus, a typical *β*-sheet in this dataset is well covered by density but not perfectly separated from its surroundings, and sheets with markedly weak agreement form a small subset of the dataset.

Precision and recall at the optimal threshold point to the same conclusion. Median recall (0.7708) was slightly higher than median precision (0.7467), and the same pattern held for the means (0.7637 and 0.7302). This suggests that the expected *β*-sheet region is usually well covered by density, while density in the surrounding shell often remains above threshold and is the main factor limiting the score.

### 4.2 Variation Across Resolution Ranges

Median SAF decreased steadily with resolution, from 0.7595 in Bin 1 (4.5–5.5 Å) to 0.7408 in Bin 2 (5.5–6.5 Å) and 0.7115 in Bin 3 (6.5–8.0 Å). The means followed the same order (0.7465, 0.7211, and 0.6981). Recall can be made high at any resolution by lowering the density threshold, so it does not by itself indicate how well the density represents the *β*-sheet. Precision, which reflects how clearly the sheet density is separated from the surrounding shell, is the more informative component. Median precision fell from 0.7601 to 0.7396 and 0.7083 across the bins, a larger decrease than that of median recall (0.7782, 0.7669, and 0.7568), so the decline in SAF reflects reduced separation rather than reduced coverage. This trend may be related to the loss of detail at lower resolution, where density associated with the *β*-sheet may become less distinguishable from density in neighboring background regions.

## 5 Conclusion

This study presents Surface-Aligned Fitting (SAF), a geometric method for assessing density agreement for individual *β*-sheets in medium-resolution cryo-EM maps. SAF uses the centerlines of constituent *β*-strands to define an expected *β*-sheet region and a surrounding shell. It evaluates density coverage within the expected region and separation from surrounding density across multiple thresholds, reporting the maximum modified J-score as the SAF score.

Applied to 3,627 *β*-sheets from 862 PDB–chain combinations representing 474 PDB–EMDB pairs, SAF produced scores ranging from 0.4283 to 0.9465, with a median of 0.7461. Median SAF scores decreased across the three resolution ranges, from 0.7595 in the 4.5–5.5 Å bin to 0.7408 in the 5.5–6.5 Å bin and 0.7115 in the 6.5–8.0 Å bin. These results, together with visual inspection of representative *β*-sheets, demonstrate the ability of SAF to characterize differences in local density agreement at the individual *β*-sheet level across the evaluated resolution ranges.

SAF is intended to complement, rather than replace, existing map–model validation approaches by providing a measure focused on assessing the geometric fit of individual *β*-sheets. Future work will investigate whether SAF can facilitate improved model fitting in medium-resolution cryo-EM maps and examine the relationship between SAF scores and local resolution.

## 8 Data availability

The cryo-EM density maps and corresponding atomic models analyzed in this study are publicly available through the Electron Microscopy Data Bank (EMDB) and the Protein Data Bank (PDB), respectively. The accession identifiers of the structures included in this study will be made available as Supplementary Information upon formal publication of the manuscript.

## Code Availability

The source code implementing the proposed Surface-Aligned Fitting (SAF) method will be made publicly available in a GitHub repository upon publication.

